# An Iroquois homeobox gene paces reproductive aging through a non-cell-autonomous support-cell circuit

**DOI:** 10.64898/2026.12.03.771161

**Authors:** Peter Lin, Xiaoting Dai, Maria Sun, Junhan Wang, Xinghua Li, Longhua Guo

**Author notes:** These authors contributed equally to the study (Peter Lin, Xiaoting Dai).

## Abstract

In women, the reproductive system ages faster than other organs. The upstream regulators that set the pace of this decline remain largely unknown. The sexual planarian *Schmidtea mediterranea* is exceptionally long-lived but loses fertility within two years, providing a tractable model in which to dissect the conserved molecular control of reproductive aging. Here, we identify *Smed-irx-1a*, an Iroquois homeobox gene, as a regulator whose expression progressively declines during planarian aging. *Irx-1a* is required for the differentiation of *SOSd⁺* secretory cells, an uncharacterized population that is itself downregulated with age. RNA interference-mediated knockdown of either *irx-1a* or *SOSd* in fecund adults shortens the reproductive span. We further show that both genes can act non-cell-autonomously to maintain vitelline cells, which differentiate from *sp5*⁺ progenitors and are essential for fertility. Loss of *β-catenin*, a *sp5* regulator, resulted in anterior expansion of vitelline cells and “fission”. Our findings uncover a support-cell circuit that limits the reproductive span and extend the long-studied Iroquois family into the biology of reproductive aging, motivating tests of an analogous role in the mammalian gonad.

## INTRODUCTION

Reproductive aging in women involves the progressive deterioration of multiple interconnected components of the female reproductive system, culminating in menopause at a median age of approximately 51 years (Gold, 2011). As the global trend toward delayed childbearing continues, with the mean age at first birth exceeding 30 in many high-income countries (Mills *et al*, 2011), the gap between social reproductive timelines and biological constraints has widened. Addressing this gap requires identification of upstream regulators that coordinate the transition from a youthful to an aged reproductive state, knowledge that may ultimately inform strategies to preserve or restore fertility. Our understanding of these mechanisms governing the pace of reproductive aging remain limited (Jin *et al*, 2025; Luo *et al*, 2010; Templeman *et al*, 2020). Research of reproductive aging in laboratory animal models can greatly facilitate this process.

The sexual strain of the planarian *Schmidtea mediterranea* offers a uniquely tractable system for dissecting such mechanisms. Planarians are free-living flatworms (phylum Platyhelminthes) renowned for their regenerative capacity, which is fueled by a population of adult pluripotent stem cells termed neoblasts (Baguñà *et al*, 1989; Newmark & Sanchez Alvarado, 2002; Reddien & Sanchez Alvarado, 2004; Umesono *et al*, 2011; Wagner *et al*, 2011; Zeng *et al*, 2018). Strains of *S. mediterranea* reproduce either asexually, through transverse fission followed by regeneration of missing body parts, or sexually (Guo, 2025; Newmark & Sanchez Alvarado, 2002). Sexual planarians are simultaneous hermaphrodites possessing a complete male and female reproductive system. The male system comprises numerous testes distributed dorsolaterally, whereas the female system features a pair of ovaries positioned ventrally, posterior to the cephalic ganglia. Ciliated oviducts and sperm ducts run along the ventral nerve cords, connecting the gonads to the copulatory apparatus and gonopore. Over the past two decades, the molecular anatomy and developmental regulators of this reproductive system have been extensively characterized (Chong *et al*, 2013; Issigonis *et al*, 2022; Khan & Newmark, 2022; Li *et al*, 2021; Wang *et al*, 2010).

Despite being long-lived and maintaining a neoblast population throughout life, sexual *S. mediterranea* undergo a progressive, age-dependent decline in fertility: fecundity in the sexual LAF strain drops from approximately 50% at day 200 to near 0% by day 500 (Dai *et al*, 2025). This reproductive decline is accompanied by deterioration of tissue architecture, sensory organs, and motility, as well as elevated oxidative stress (Dai & Guo, 2025; Dai *et al*., 2025). The rate of fertility loss varies between genetic lines, further implicating genetic regulation of reproductive aging (Dai *et al*., 2025). A recent study suggested that drift in positional information contributes to ectopic development of ovaries and fertility loss (Verdesca *et al*, 2026). Moreover, amputation followed by whole-body regeneration reverses these age-associated changes globally, restoring fertility to youthful levels (Dai *et al*., 2025; Verdesca *et al*., 2026) and rejuvenating tissues at physiological, cellular, and molecular levels, even in regions distal to the injury site (Dai *et al*., 2025). This aging and regeneration-induced rejuvenation paradigm provides a unique experimental platform to identify the molecular programs that drive or potentially reset reproductive aging.

The Iroquois (*Irx*) gene family encodes a conserved group of TALE-class homeodomain transcription factors with essential roles in patterning and cell fate specification across metazoans (Cavodeassi *et al*, 2001). In vertebrates, six *Irx* genes are organized into two genomic clusters, *IrxA* (*Irx1*, *Irx2*, *Irx4*) and *IrxB* (*Irx3*, *Irx5*, *Irx6*), that arose through whole-genome duplications, whereas invertebrates typically possess fewer ancestral copies (Irimia *et al*, 2008; Peters *et al*, 2000). In zebrafish, *irx1* is encoded by two paralogs, *irx1a* and *irx1b*; whereas double homozygous mutants are postnatally lethal, single homozygous mutants are viable and fertile but spontaneously develop hyperplasia and tumors in organs where the genes are normally expressed, including the testis and ovary (Jung *et al*, 2019). These observations hint at roles for *Irx* genes in gonadal homeostasis that extend beyond development.

Indeed, emerging evidence points to specific functions for *Irx* genes in the female reproductive system specifically. In the mouse, *Irx3* and *Irx5* are expressed in pre-granulosa cells of the developing ovary. During germline nest breakdown and primordial follicle formation, *Irx3* transitions to oocyte-specific expression while *Irx5* becomes restricted to granulosa cells; together, the two cooperate across neighboring cell types to establish the intercellular contacts essential for follicle integrity (Fu *et al*, 2020; Fu *et al*, 2018). Loss of both genes disrupts granulosa cell–oocyte communication and leads to rapid follicle death (Fu *et al*., 2018). Loss of *Irx3* or *Irx5* alone resulted in reduced fertility (Fu *et al*., 2020). In zebrafish, single-cell transcriptomic profiling of the juvenile ovary identified *irx3a* and *irx5a* as markers of pre-follicle cell populations, suggesting that the role of *Irx* genes in somatic gonadal cell specification is conserved across vertebrates (Liu *et al*, 2022). In *Caenorhabditis elegans*, the sole Iroquois ortholog *irx-1* has been characterized as a Hox target gene required for motor neuron identity (Catela *et al*, 2025) and is expressed in a sexually dimorphic, male-enriched pattern (Haque *et al*, 2024). Notably, *irx-1* is also expressed in the intestine, the organ responsible for synthesizing and secreting vitellogenin yolk proteins destined for developing oocytes, where it functions as a top pro-aging transcription factor: its expression is upregulated 3.6-fold during aging, and intestine-specific knockdown reduces age-associated barrier dysfunction (Wang *et al*, 2022). In planarians, four *Irx* genes were identified (Kerner *et al*, 2009). One of them was reported to be expressed near the cephalic ganglia in *ChAT*⁺ neurons (Cowles *et al*, 2014) and another was reported to be functionally responsible for fate specification of dopaminergic neurons (Clay *et al*, 2025; King *et al*, 2024). Despite these advances, the role of *Irx* genes in reproductive aging has not been investigated in any organism, and the functional significance of *Irx*-dependent somatic support for germ cell maintenance during aging remains untested.

Here, we show that *Smed-irx-1a* drives the differentiation of *SOSd*⁺ cells, a secretory cell type of previously unknown function (Dai *et al*., 2025). Both *irx-1a* and *SOSd* decline in expression with age, and are restored after regeneration. Functional perturbation of either *irx-1a* or *SOSd* alone by RNA interference in fecund adults leads to loss of vitelline support cells in the female reproductive system and a significantly shortened reproductive span. Our findings link an Iroquois family gene to reproductive aging through a non-cell-autonomous mechanism mediated by female support cells and suggest that the conserved Irx family may play analogous, yet unexplored, roles in mammalian reproductive decline.

## Results

### The Iroquois homeobox gene *irx-1a* regulates reproductive aging in sexual planarians

The *Schmidtea mediterranea* genome contains four Iroquois family genes (Kerner *et al*., 2009). Two of these, *Smed-irx-1* and *Smed-irx-2*, encode proteins with both the characteristic homeodomain and the Iroquois (IRO) box domain. The remaining two genes lack the IRO box domain but are closely related in sequence to *Smed-irx-1*; we have named them *Smed-irx-1a* and *Smed-irx-1b* (**Fig 1A**). Phylogenetic analysis placed all four planarian Iroquois genes basal to the vertebrate family and clearly separating them from the MKX family of homeodomain-containing transcription factors (**Fig EV1**).

**Figure 1:**
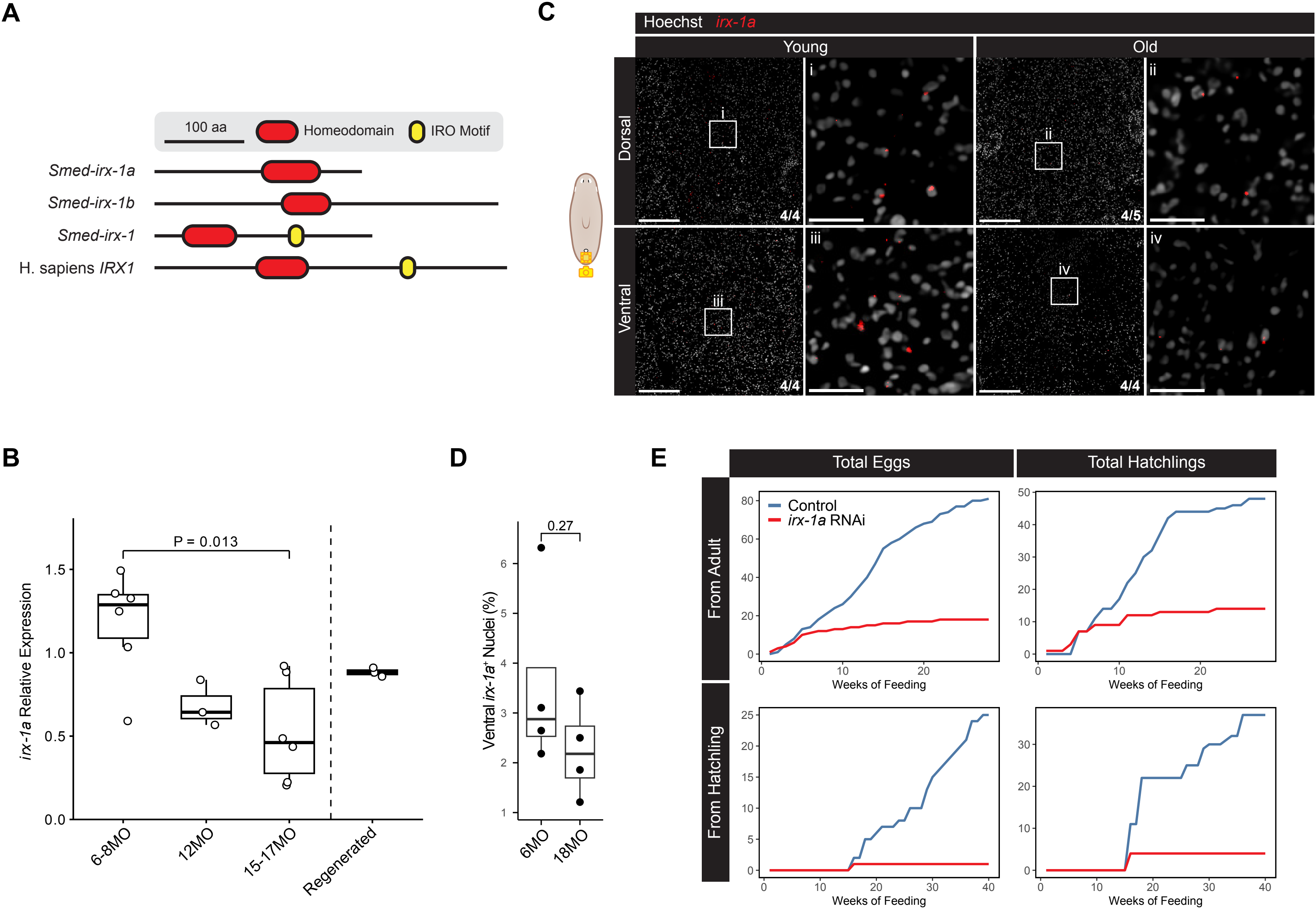
The Iroquois homeobox gene *irx-1a* paces reproductive aging in sexual planarians. A. Domain organization of *Smed-irx-1a*, *Smed-irx-1b*, *Smed-irx-1*, and Human *IRX1*. B. Quantitative PCR (qPCR) quantifying the relative expression of *irx-1a* at different ages, and after regeneration in older ages. Each point is one animal (n = 6, 3, 6 and 3 animals). Regenerated animals: 42MO-AMP2X-7MO, 28MO-AMP2X-7MO, 42MO-AMP1X-10MO, that are 7 months, 7 months and 10 months after the last amputation and regeneration before RNA extraction. Total RNA was extracted from whole animals. Boxes show median and interquartile range; whiskers extend to the most extreme value within 1.5 × IQR. Statistics were computed on log2-transformed values: one-way ANOVA, F(3,14) = 4.62, P = 0.019, followed by Tukey’s HSD. The significant pairwise comparison is marked (6–8 mo vs 15–17 mo, adjusted P = 0.013). C. HCR-FISH images showing *irx-1a* localization in the dorsal and ventral domains of young (6MO) and old planarians (18MO). Scale bar 150µm in large view panels, 30µm in panels i-iv. N=4-5 biological replicates. D. Quantification of Figure 1C for the percentage of *irx1a*^+^ nuclei to total nuclei. Dots represent individual animals. Welch’s t-test. P=0.27. Boxes show median and interquartile range; whiskers extend to the most extreme value within 1.5 × IQR. E. Cumulative egg and hatchling production by weeks of RNAi feeding. RNAi was performed in both adulthood (fed 5-6MO to 12-13MO) and hatchling stages (fed starting 2 weeks old until 9MO). n=28 starting from adults, n=10 starting from hatchlings.

We next asked whether the expression of any planarian *Irx* genes changes during reproductive aging and rejuvenation. Quantitative RT-PCR (RT-qPCR) revealed that *Smed-irx-1a* (hereafter *irx-1a*) is significantly downregulated between the highly fecund stage (6-8 months old, MO) and the infertile stage (15-17 MO) (**Fig 1B**). Seven to ten months after regeneration, the age-associated reduced expression was elevated to lower bounds of fertile ages (**Fig 1C**). To assess this decline at single-cell resolution, we performed HCR-FISH in young (6 MO) and old (18 MO) adults of the LAF strain. *Irx-1a* puncta were closely associated with nuclei at both the dorsal and ventral surfaces of the animal (**Fig 1C**). Three-dimensional reconstruction and quantification of entire z-stack images using Imaris revealed a strong trend toward reduced *irx-1a*⁺ cells in aged animals (**Fig 1D**).

To determine whether the age-dependent decline in *irx-1a* expression contributes functionally to reproductive senescence, we performed RNAi by feeding and tracked fertility over 31 weeks by counting eggs and hatchlings. Knockdown of *irx-1a* initiated in fecund adults significantly reduced both total egg production and hatchling numbers (**Fig 1E, top**). This effect was even more pronounced when RNAi was initiated at the young hatchling stage (**Fig 1F, bottom**). These results demonstrate that reduced *irx-1a* expression is sufficient to accelerate reproductive senescence in planarians.

### *Irx-1a* drives the differentiation of *SOSd⁺* secretory cells

To identify the cell types expressing *irx-1a*, we mined a published single-cell RNA sequencing dataset (Dai *et al*., 2025) and found *irx-1a* transcripts in three major populations: *th*⁺ dopaminergic neurons, *SOSd*⁺ secretory cells and progenitors of *SOSd*⁺ secretory cells (**Fig 2A-B, Fig EV2**). HCR-FISH confirmed *irx-1a* expression in all cell types (**Fig 2C-D**). *SOSd* was previously identified as a Planarian Age-associated Gene (PAG) whose expression is downregulated in aged animals and restored following regeneration (Dai *et al*., 2025). *SOSd*⁺ cells represent an uncharacterized secretory cell type distributed between the epidermal layer and the parenchymal space on both dorsal and ventral surfaces. Neither the function of the *SOSd* gene product nor the physiological role of *SOSd*⁺ cells had been determined.

**Figure 2:**
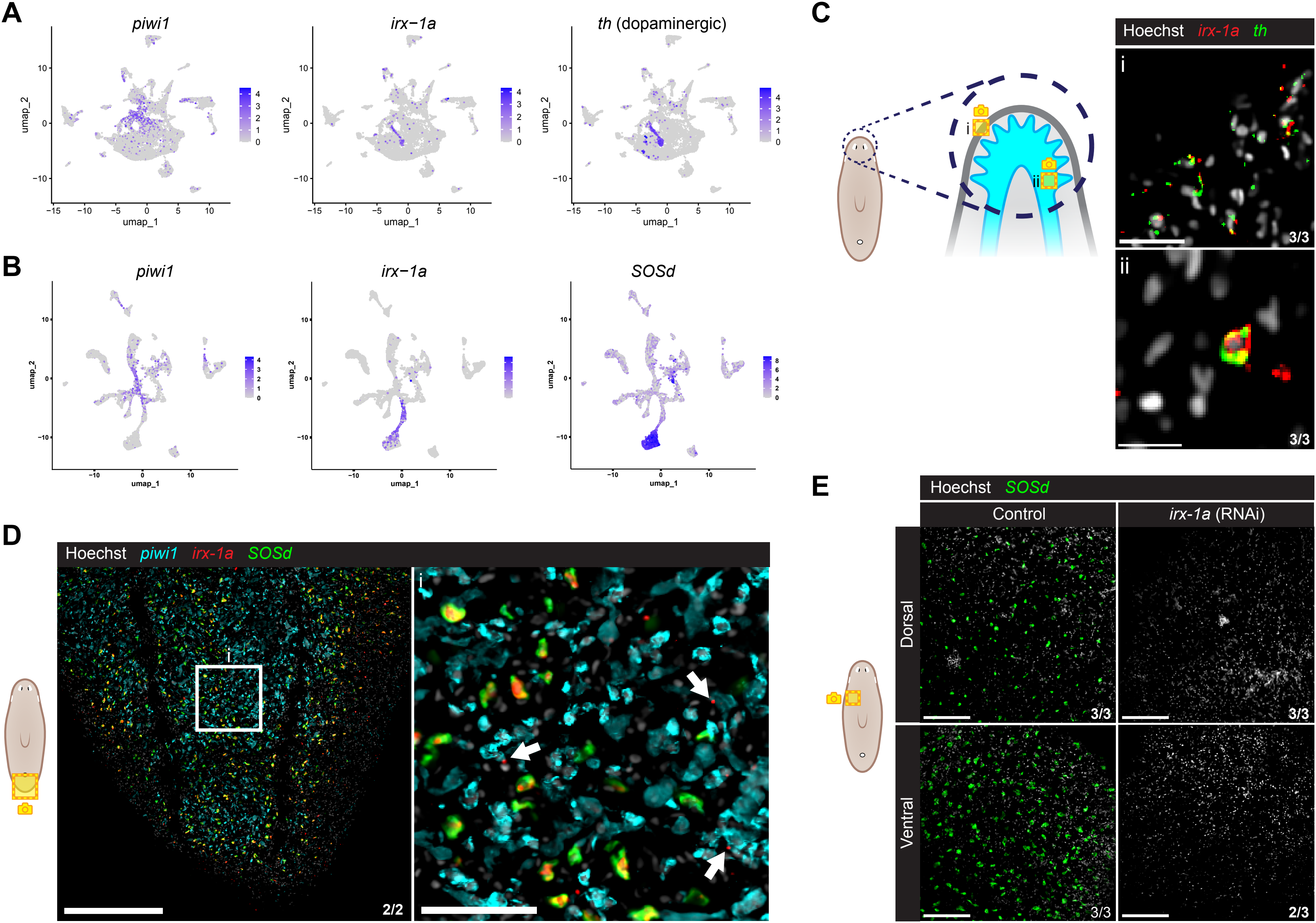
*Irx-1a* drives the differentiation of *SOSd⁺* secretory cells. A. Uniform manifold approximation and projection (UMAP) visualization of the expression of *piwi1*, *irx-1a*, and *th* in neural tissues. B. UMAP visualization of the expression of *piwi1*, *irx-1a*, and *SOSd* in secretory tissues. C. HCR-FISH images showing the expression of *irx-1a* in *th*^+^ dopaminergic neurons in the ventral domain of 6MO planarian. Imaging regions: (i) subepidermal; (ii) central ganglia. Scale bar 30µm in i, 15µm in ii. N=3. D. HCR-FISH images showing expression of *piwi1*, *irx-1a*, and *SOSd* in the ventral domain of 6MO planarians. White arrows point to colocalization of *piwi1* and *irx-1a* signals. Scale bar 300µm in large view panel, 60µm in i. N=2. E. HCR-FISH images showing the density of *SOSd*⁺ cells in the dorsal and ventral domains after 10 rounds of weekly feeding with control or *irx1-a* RNAi food in mature regenerated animals (LAF5MO-2Mpa-6Mpa, Mpa=months post amputation). Scale bar 150µm. N=3.

The expression of *irx-1a* in *SOSd*⁺ progenitors raised the possibility that *irx-1a* functions as a transcription factor driving *SOSd*⁺ cell differentiation. To test this, we performed *irx-1a* RNAi and assessed *SOSd* expression by HCR-FISH. Strikingly, *irx-1a* knockdown was sufficient to completely abolish *SOSd* expression (**Fig 2E**), likely eliminating the entire *SOSd*⁺ cell population. We conclude that *irx-1a* is required for the specification or maintenance of *SOSd*⁺ secretory cells.

### *SOSd*⁺ cells decline with age, and *SOSd* knockdown alone shortens the reproductive span

The *SOSd* gene encodes a protein containing a von Willebrand Factor type D (VWFD) domain (**Fig 3A**), an ancient polymerization module found across Metazoa that is characteristic of secreted proteins that assemble into large extracellular polymers (Ruperti *et al*, 2024; Sadler, 2009). Consistent with the age-dependent decline in *irx-1a* expression and with prior scRNA-seq data showing reduced SOSd transcript levels in aged animals (Dai & Guo, 2025; Dai *et al*., 2025), HCR-FISH revealed a marked decrease in *SOSd*⁺ cells in old (18 MO) planarians compared with young (6 MO) animals (**Fig 3B**). This parallel decline supports a model in which reduced *irx-1a* expression in aged animals directly leads to a decrease of *SOSd*⁺ cells.

**Figure 3:**
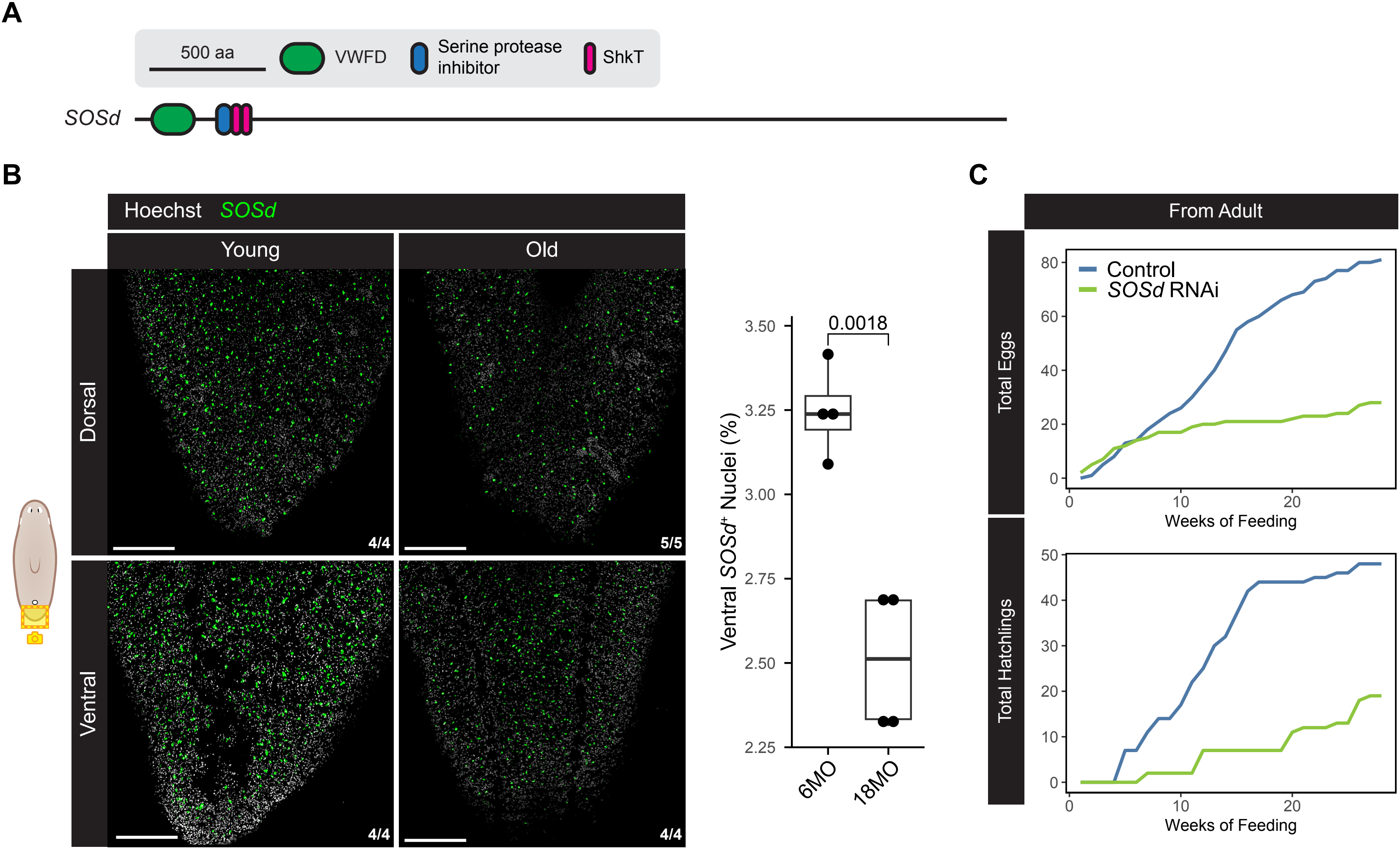
*SOSd*⁺ cells decline with age and paces reproductive aging. A. Domain organization of *SOSd*. VWFD: von Willebrand Factor type D, ShkT: ShK toxin domain B. HCR-FISH images showing the density of *SOSd*⁺ cells in the dorsal and ventral domains of young (6MO) and old planarians (18MO). Scale bar 250µm. N=4-5. Quantification for the percentage of *SOSd*⁺ nuclei to total nuclei. Dots represent individual data points. Statistical significance (p=0.0018, Welch’s t-test) is indicated above brackets. Boxes show median and interquartile range; whiskers extend to the most extreme value within 1.5 × IQR. C. Cumulative egg and hatchling production by weeks of RNAi feeding. Animals fed control or *SOSd* RNAi food weekly from 5-6MO to 12-13MO. X-axis indicates weeks of RNAi feedings. N=28.

To determine whether *SOSd*⁺ cells mediate the effects of *irx-1a* on reproductive aging, we knocked down the *SOSd* gene alone in young fecund adults (5-6 MO) and tracked fertility over 31 weeks. Reduction of *SOSd* expression was sufficient to recapitulate the shortened reproductive span observed upon *irx-1a* knockdown (**Fig 3C**). Together, these data establish *irx-1a* as a critical upstream regulator of *SOSd*⁺ cell and show that loss of *SOSd*⁺ cells or loss of *SOSd* gene alone is sufficient to accelerate reproductive senescence.

### *Irx-1a* and *SOSd* maintain vitelline cells in the female reproductive system

To understand how loss of *irx-1a* or *SOSd* leads to a shortened reproductive span, we performed HCR-FISH in the three primary reproductive tissues, ovaries, testes, and vitelline glands, as well as *th*⁺ dopaminergic neurons in 8 MO RNAi animals. Unexpectedly, both *irx-1a* and *SOSd* knockdown animals displayed a dramatic reduction in *tyrosinase*⁺ mature vitelline cells, whereas testis and ovary cell populations were not significantly affected (**Fig 4A-D, Appendix Figure S1**). Dopaminergic neuron numbers were similarly unchanged by *irx-1a* RNAi alone (**Fig 4E**), consistent with a recent report (Clay *et al*., 2025). These results indicate that *irx-1a* and *SOSd* regulate the reproductive span specifically by maintaining vitelline cells.

**Figure 4:**
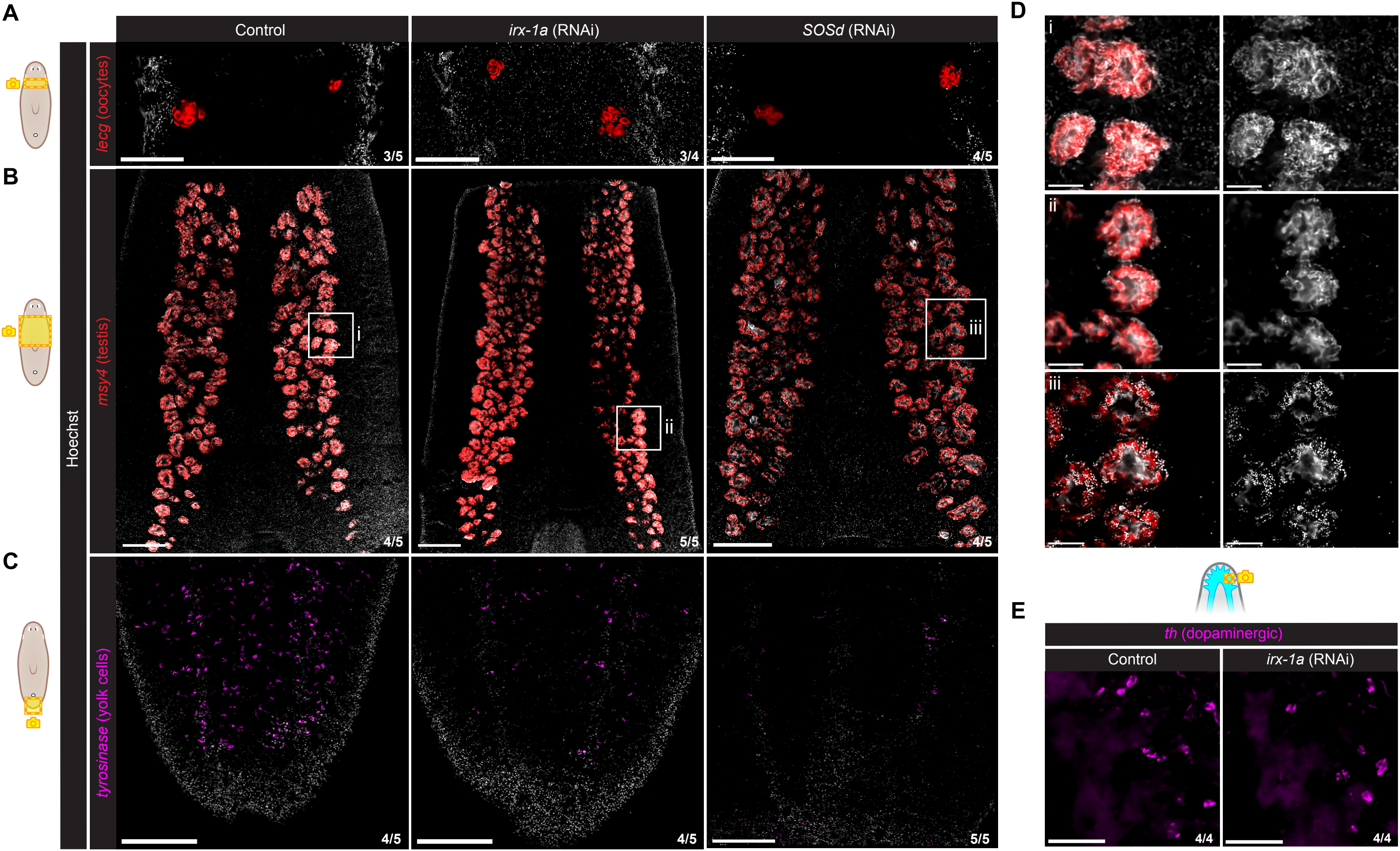
*Irx-1a* and *SOSd* specifically maintain vitelline cells in the reproductive system. A. Representative HCR-FISH images showing *lecg*^+^ oocytes in the ventral domain of animals fed control, *irx-1a*, or *SOSd* RNAi food for 8 weeks until 8MO. Fraction shown indicates the number of samples with at least 2 contralateral ovaries. Scale bar = 250µm. N=4-5. B. Representative HCR-FISH images showing *msy4*^+^ testis in the dorsal domain of animals fed control, *irx-1a*, or *SOSd* RNAi food for 8 weeks until 8MO. Scale bar = 500µm. N=5. C. Representative HCR-FISH images showing *tyrosinase*^+^ yolk cells in the ventral domain of animals fed control, *irx-1a*, or *SOSd* RNAi food for 8 weeks until 8MO. Scale bar = 300µm in panels 1 and 2, 250µm in panel 3. N=5. D. Enlarged HCR-FISH images showing normal sperm differentiation towards the center of testis lobes. Scale bar = 100µm. E. Representative HCR-FISH images showing th^+^ dopaminergic neurons in the ventral domain of animals fed control or *irx-1a* RNAi food for 8 weeks until 8MO. Images are z-projections (projection type: maximum intensity) of 15 z-stacks. Scale bar = 50µm. N=4.

### *Irx-1a* and *SOSd* promote reproductive longevity by maintaining the vitelline system

To test directly whether loss of vitelline cells mediates the reduced reproductive span in *irx-1a* and *SOSd* knockdown conditions, we sought an independent method to deplete vitelline cells. Previous study identified *klf4^+^* cells as stem cells for the vitelline system (Issigonis *et al*., 2022). As loss of *klf4* expression has a pleiotropic effect including removing all germ cells (Issigonis *et al*., 2022), a more specific regulator downstream of *klf4^+^* stem cells to deplete vitelline cells is favored. Mining the published scRNA-seq dataset (Dai *et al*., 2025), we identified *sp5*, a transcriptional target of the Wnt/β-catenin signaling pathway (Tewari *et al*, 2019), as a gene highly enriched in the neoblast population co-expressing *cpeb1* (**Fig 5A**). Because *cpeb1* is required for the development of both oocytes and vitelline cells downstream of *klf4* (Issigonis *et al*., 2022; Rouhana *et al*, 2017; Steiner *et al*, 2016), we hypothesized that *sp5* may mark vitelline cell progenitors. In addition, we performed *sp5* RNAi (**Fig 5B**) on fertile animals to examine if *sp5* knockdown would deplete vitelline cells and reduce fertility. HCR-FISH confirmed that *sp5* is localized to the nuclei of *tyrosinase*⁺ vitelline cells, establishing *sp5⁺* cells as putative vitelline cell progenitors (**Fig 5C**).

**Figure 5:**
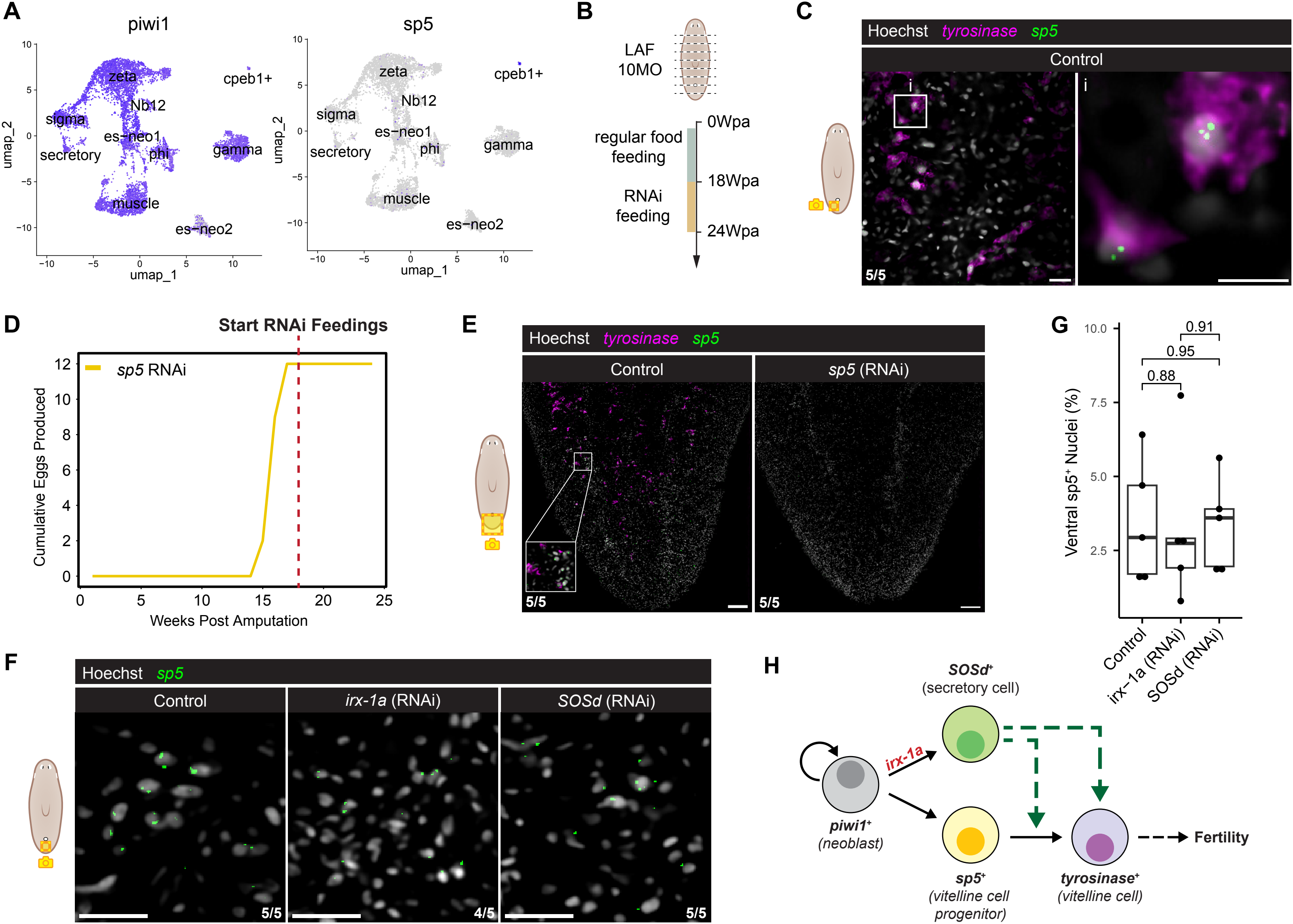
*Irx-1a* and *SOSd* promote reproductive longevity by maintaining the vitelline system. A. UMAP visualization of the expression of *piwi1* and *sp5* in neoblast cells. B. Diagram showing *sp5* RNAi experimental design. 10MO-18Wpa animals fed control or *sp5* RNAi food weekly for 7 times. C. HCR-FISH images showing the expression of *sp5* in *tyrosinase*^+^ yolk cells in the ventral domain of control animals. Scale bar = 20µm in large view panel, 10µm in i. N=5. D. Cumulative egg production by weeks in *sp5* RNAi animals. N=40. E. HCR-FISH images showing the density of *tyrosinase*^+^ yolk cells as well as *sp5*^+^ cells in the ventral domain of control and *sp5* RNAi animals. Scale bar 1= 00µm. N=5. F. HCR-FISH images showing *sp5* localization in the ventral domain of animals fed control, *irx-1a*, or *SOSd* RNAi food weekly for 8 weeks until 8MO. Scale bar = 30µm. N=5. G. Quantification of Figure 5F for the percentage of *sp5*^+^ nuclei to total nuclei. Dots represent individual animals. Welch’s t-test. p=0.88 comparing control and irx-1a RNAi. p=0.95 comparing control and SOSd RNAi. p=0.91 comparing irx-1 RNAi and SOSd RNAi. Boxes show median and interquartile range; whiskers extend to the most extreme value within 1.5 × IQR. H. A model of *irx1a-SOSd* axis mediating the differentiation of *sp5*^+^ vitelline progenitor cells into *tyrosinase*^+^ vitelline cells and/or the maintenance of vitelline cells.

Egg production ceased within one week of RNAi feeding and did not resume throughout the RNAi period (**Fig 5D**). After seven weeks of knockdown, HCR-FISH analysis revealed that vitelline cells were severely depleted in *sp5* RNAi animals (**Fig 5E, Fig EV3**), whereas ovaries and testes were not significantly affected (**Fig EV3–4**). A modest reduction in oocyte numbers was observed (**Fig EV4**). These data confirm that vitelline cells are essential for fertility and that their loss is sufficient to abolish reproductive output.

Importantly, neither *irx-1a* nor *SOSd* RNAi significantly altered the number of *sp5⁺* progenitor cells (**Fig 5F–G**), indicating that *irx-1a* and *SOSd* do not act at the level of progenitor specification or maintenance. Rather, their requirement lies downstream, either at the step of differentiation from *sp5⁺/CPEB1^+^* progenitors into mature vitelline cells, or in the maintenance of differentiated vitelline cells (**Fig 5H**).

### A non-cell-autonomous mechanism links *irx-1a*, *SOSd*⁺ cells, and vitelline cell maintenance

*SOSd* transcripts were not detected in *tyrosinase*⁺ vitelline cells (**Movie EV1**). In addition, the two types of cells are more than 10μm apart, with SOSd cells right beneath the epidermal layer and vitelline cells in the parenchymal space (**Movie EV1**). These data suggest that *SOSd* regulates vitelline cell and reproductive aging through a non-cell-autonomous mechanism. Although *irx-1a* was detected in a small proportion of differentiated *tyrosinase*⁺ cells (**Appendix Figure S2**), *irx-1a*⁺;*tyrosinase*⁺ double-positive cells constitute only 1.65% (+/-0.63% SD) of the *tyrosinase^+^* lineage (**Appendix Table S2**),. Given that *irx-1a* RNAi completely eliminated *SOSd*⁺ cells (**Fig 2E**) and nearly completely abolished the *tyrosinase^+^* cell population (**Fig 4C**), we propose that the primary route through which age-dependent *irx-1a* decline paces reproductive aging is by impairing the differentiation of *SOSd*⁺ secretory cells, whose loss in turn drives non-cell-autonomous decline of vitelline cells (**Fig 5H**). This model positions the *irx-1a*-*SOSd* axis as a key regulatory module linking somatic support cell function to the pace of female reproductive aging.

To further investigate potential non-cell-autonomous mechanisms, we treated infertile old planarians with either lysate from fertile planarians or water conditioned by fertile planarians for one week (**Appendix Figure S3**). Over 8 weeks of lysate administration, the treatment group yielded 1 egg and the untreated control group yielded 3 eggs; none of these eggs successfully hatched. In a parallel experiment using fertile versus infertile-planarian-conditioned water, infertile old planarians in both cohorts unexpectedly produced eggs and hatchlings at rates exceeding typical senescent populations. However, no significant differences were detected between the two conditioned-water groups. Given these unexpected baseline increases, further replication with more stringent controls, including age matching, density standardization, and fresh-water controls, is required before conclusions can be drawn regarding the effects of conditioned water.

### *β-catenin* regulates *sp5*, reproduction and mid-point “fission” in sexual planarians

Gene *sp5* was reported as a target of Wnt/*β-catenin* signaling (Tewari et al., 2019), which regulates position identity of the planarians (Gurley *et al*, 2008; Petersen & Reddien, 2008), fission in asexual planarians (Arnold *et al*, 2019) and was recently suggested to regulate reproductive aging in sexual planarians (Verdesca *et al*., 2026). Hence, it is interesting to examine whether drift of Wnt/*β-catenin* signaling regulates reproductive aging (Verdesca *et al*., 2026) through *sp5* and vitelline cells. We fed two groups of planarians (1MO and 4.5MO) with *β-catenin* RNAi food twice a week and examined the phenotypes at different days following the first feeding.

The most striking phenotype we observed is mid-body fission (**Fig 6A-B**) that occurred in both 1MO and 4.5MO planarians. It developed as a lesion and progressed into a hole (**Fig 6A**). After 3 weeks of feeding, the animals fissioned into anterior and posterior fragments (**Fig 6A-B**). The fissioning phenotype is more severe in 4.5MO animals than in 1MO animals. We confirmed loss of *sp5* expression after being fed 3 weeks of *β-catenin* RNAi with quantitative PCR (**Fig 6C**). We found fission fragments that had already tranformed into two-headed planarians 4 weeks post feeding, a classical *β-catenin* RNAi phenotype (**Fig EV5A**) (Gurley *et al*., 2008; Petersen & Reddien, 2008), confirming the accuracy and efficacy of the experiments.

**Figure 6:**
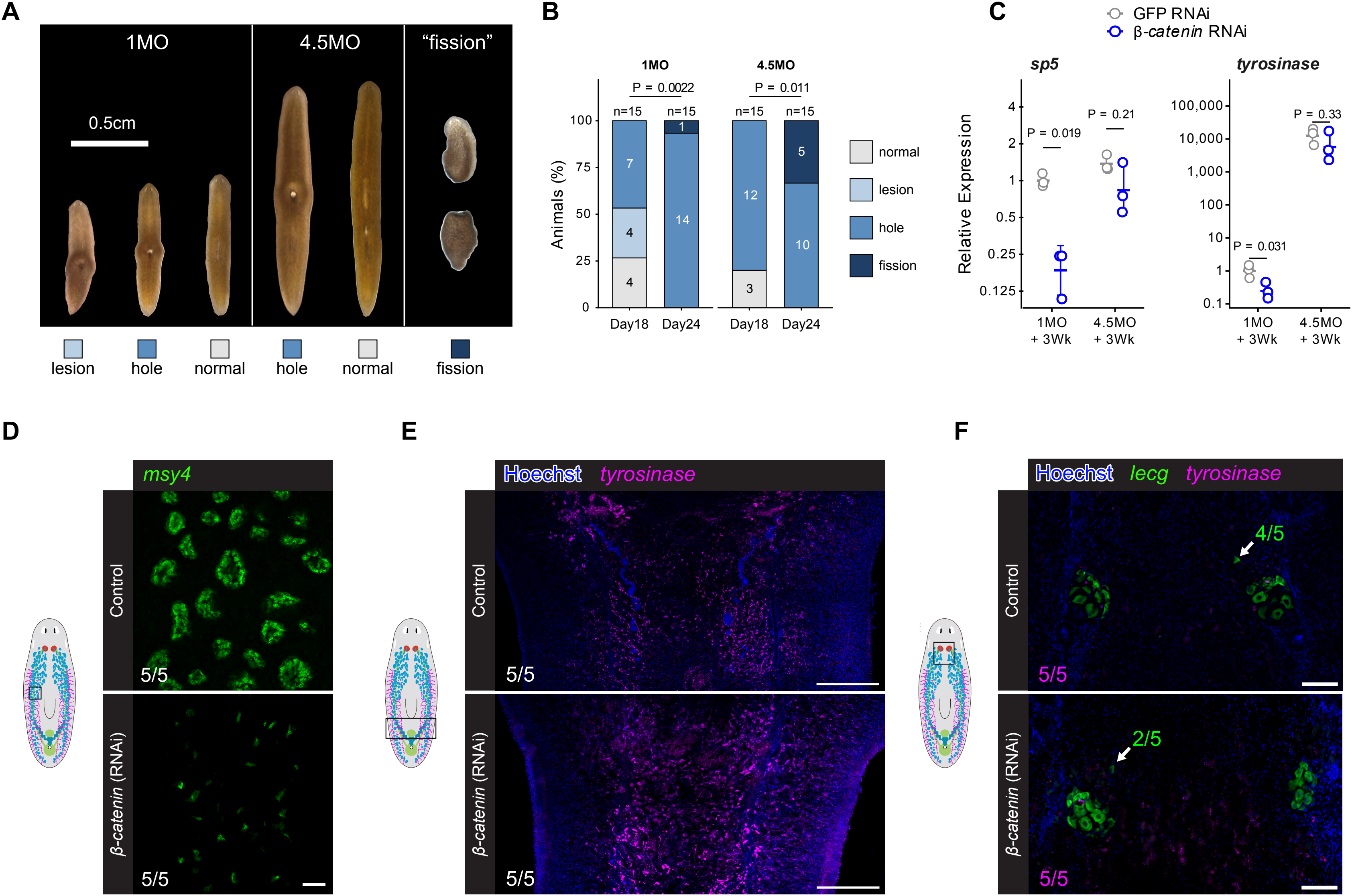
Loss of *β-catenin* leads to mid-point fission, reduced sp5 expression and anterior expansion of vitelline cells. A. 6 RNAi feeding (100ng of β-catenin dsRNA per μl of liver) in both 1MO and 4.5MO animals for 3 weeks. Lesions progress to holes and eventually fission at mid-point of the body. Scale bar = 0.5cm. B. Progression of phenotypes in a group of 15 animals from day 18 to day 24 since the first RNAi feeding. The phenotype distributions at day 18 and day 24 were compared with a two-sided Fisher’s exact test. P values were corrected across the two age groups with the Holm method. N=15. C. Quantitative PCR of sp5 (left) and tyrosinase (right) in animals fed GFP dsRNA (grey) or β-catenin dsRNA (blue) for one month, starting at 1 month (1MO + 1MO) or 4.5 months (4.5MO + 1MO) of age. Each open circle is one animal (n = 3 per group); the horizontal line is the geometric mean and the whiskers span the geometric mean ×/÷ the geometric s.d.. Expression of each gene is relative to its GFP RNAi group; y axes are log-scaled. P values are two-sided Welch’s t-tests on log2-transformed values comparing *β-catenin* RNAi with GFP RNAi within each cohort. P=0.019 comparing sp5 expression in 1MO+1MO control and β-catenin RNAi animals, p=0.21 comparing sp5 expression in 4.5MO+1MO control and β-catenin RNAi animals. P=0.031 comparing tyrosinase expression in 1MO+1MO control and β-catenin RNAi animals, p=0.33 comparing tyrosinase expression in 4.5MO+1MO control and β-catenin RNAi animals D. HCR-FISH images showing male germ stem cells (msy4^+^) in *β-catenin* RNAi and GFP RNAi conditions. Scale bar = 100µm. N=5. E. HCR-FISH images showing *tyrosinase*^+^ yolk cells in *β-catenin* RNAi and GFP RNAi conditions. Imaging area is posterior to pharynx. Scale bar = 500µm. N=5. **F.** HCR-FISH images showing *tyrosinase*^+^ yolk cells and oocytes (lecg^+^) in *β-catenin* RNAi and GFP RNAi conditions. 5 out of 5 animals showed consistent anterior expansion of vitelline cells in *β-catenin* RNAi condition. 4 out of 5 (control) and 2 out of 5 (*β-catenin* RNAi) had ectopic ovaries. Scale bar = 100µm.

Next, we examined the reproductive system with HCR staining in the 4.5MO group before fission occurred (**Fig 6D-F**). We found loss of male germ stem cells (**Fig 6D**), but no obvious changes in vitelline cells in the tail (**Fig 6E**). In the anterior regions, we observed 4 out of 5 and 2 out of 5 planarians with ectopic ovaries in the control RNAi group and in the *β-catenin* RNAi group respectively (Fig EV5B). Interestingly, vitelline cells expanded to the anterior regions of the animals showing higher density in 5 out of 5 animals, compared to control conditions (**Fig 6F**). Quantitative PCR confirmed a trend of reduction of overall transcripts for *tyrosinase* in 4.5MO animals, but not as strong as in 1MO animals, similar to the effect of *sp5* reduction after *β-catenin* RNAi (**Fig 6C**).

## DISCUSSION

Our studies reveal that *irx-1a* is a transcription factor necessary for the differentiation of *SOSd+* secretory cells with previously unreported functions. Loss of *irx-1a* led to the depletion of *SOSd+* secretory cells as a direct target, and vitelline cells as an indirect target, resulting in reduced fertility and accelerated reproductive aging. Loss of the *SOSd* gene alone was sufficient to abolish vitelline cells and recapitulate fertility defects of *irx-1a* RNAi. Expression of both *SOSd* (Dai et al., 2025) and *irx-1a* decreases as sexual planarians age. Hence, our loss of function studies of *SOSd* and *irx-1a* established a link between the evolutionarily conserved Iroquois homeobox gene family, somatic support cells and the pace of female reproductive aging.

High expression of irx-1a/SOSd during fecund stages (6–8 months) decreased in infertile stages (15–17 months) and was restored following regeneration. Functional requirement of irx-1a/SOSd genes for vitelline cells and fertility, along with the expression changes, suggest irx-1a/SOSd play essential roles in gain (development) and loss (aging) of reproductive capacity. Regulatory mechanisms driving the changes of irx-1a/SOSd across ages may provide direct insights to reproductive aging. The decline of SOSd cell abundance with age (**Figure 3B**) suggest the irx-1a progenitor cells could decline in abundance or differentiation capacity during aging by either intrinsic or extrinsic regulatory mechanisms. Alternatively, age-related suppression of irx-1a/SOSd may be driven by epigenetic regulation. Whole body single cell atlas across all life stages will help clarify these mechanisms. The regeneration program reverses such decline likely through regulatory reprogramming or cellular turnover.

How *SOSd^+^* cells or the *SOSd* gene regulates vitelline cells remain unclear. The secreted factors from *SOSd^+^* cells that maintain vitelline cells could be the SOSd protein itself which contains the VWFD domain. VWFD domains are found in a diverse family of secreted extracellular proteins including von Willebrand factor (VWF), gel-forming mucins (MUC2, MUC5AC, MUC5B), SCO-spondin, FCGBP, zonadhesin, and SVEP1/Polydom. These proteins are united by their secretion into the extracellular space, where VWFD domains mediate pH-dependent, disulfide-driven polymerization to form higher-order assemblies, from the helical tubules of VWF in Weibel-Palade bodies (Zeng *et al*, 2022) to the gel-like networks of intestinal and airway mucins (Trillo-Muyo et al. 2025; Gallego et al. 2023).

Our findings highlight both consistent and distinct roles for sp5 and β-catenin relative to prior reports, likely reflecting differences in RNAi dosage, feeding schedules, or feedback interactions within the Wnt signaling pathway. Consistent with findings by Tewari et al. (2019) showing that sp5 restricts trunk identity in the tail, sp5 knockdown in our study caused a loss of posterior vitelline cells; in contrast, β-catenin knockdown did not significantly affect tail vitelline cells. Other studies report contrasting reproductive phenotypes under differing protocols: Verdesca et al. (2026) observed posterior ovary expansion or complete ovary loss following a 35-day RNAi regimen in gentamicin-treated sexual planarians, though they did not assess fissioning, testes, or vitelline cells. Vila-Farré et al. (2023) reported a loss of surfactant b⁺ vitelline cells and tsp-1⁺ shell gland cells, but observed no clear phenotypes in ovaries (differing from Verdesca et al.) or testes (differing from our study). Crucially, Vila-Farré et al. administered three feedings over 9 days at 1,000–2,000 ng/µL dsRNA, a dosage 10- to 20-fold higher than our protocol (100 ng/µL). Anteriorization of vitelline cells in our experiment could be a consequence of rescaling the Wnt signaling gradient within the anterior fragment which is about to fission into an independent animal. Together, these comparisons establish a valuable framework for the community to further dissect how the Wnt–β-catenin–sp5 regulatory axis controls positional identity and reproductive tissue patterning in sexual planarians.

Members of the planarian Iroquois gene family have been reported in the past, with a lack of naming consensus. Here we provided the sequences and names for each of these Iroquois gene family members (**Appendix Table S1**), supported by phylogenetic analysis, to facilitate future communications. The *irx-1* gene reported in Cowles et al. is the same as *irx-1a* in the current study. It was found to be expressed near the cephalic ganglia in *ChAT*⁺ neurons. No obvious phenotypes were observed after RNAi in asexual planarians (Cowles et al., 2014). Similarly, the *irx-1a* gene of the current study was reported in Clay et al. as *irx-like* gene that was expressed in *th^+^* neurons without a functional impact on *th^+^* neurons (Clay *et al*., 2025). We prefer gene *irx-4/6* in Clay et al. renamed as *irx-2* as this gene is basal to all vertebrate IRX genes (**Fig EV1**). *IRX1* reported in King et al. is the same gene as *irx-1a* in current study, whose RNAi was shown to ablate *ZAN6*^+^ parenchymal cells in asexual planarians (King *et al*., 2024), consistent with our findings as *ZAN6* is *SOSd*.

IRX1’s aging-related function is conserved from nematodes to flatworms motivates investigation in vertebrates. *Irx-1* was identified as a pro-aging factor in *C. elegans* intestine (Wang *et al*., 2022). The researchers explicitly called for cross-species validation. IRX1 regulates aging in a lophotrochozoan (planarian), across ∼600 million years of evolution, strengthens the case that IRX1’s aging function is ancestral. The tissue context differs (intestine vs. reproductive system), but both involve support cell functions. The Iroquois family has been studied for 30 years across insects and vertebrates in the contexts of neural patterning, cardiac development, and cancer, but no paper has connected any family member to reproductive aging. Our work opens a new functional dimension for a well-known gene family. These findings motivate conditional KO of Iroquois family genes in mouse gonads or reproductive tract to query aging-associated phenotypes.

While cell-intrinsic oocyte aging dominates the reproductive aging field, the contribution of support cells is increasingly recognized but mechanistically poorly understood. The IRX3/IRX5 literature (Fu *et al*., 2020; Fu *et al*., 2018) demonstrates that Iroquois genes are critical for granulosa-oocyte communication in mammals. Our finding that *irx-1a* mediates a parallel support cell function in flatworms (vitelline cells) suggests an ancient, conserved role for the Iroquois family in building the cellular microenvironment that sustains reproduction.

## MATERIALS AND METHODS

### Planarian strains, husbandry and fertility

Animals and eggs of the LAF strain of *S. mediterranea* were maintained at 18 °C in 1× Montjuïc salts, in plastic Tupperware containers, as previously described (Wang *et al*, 2007). Once a week, animals were fed with organic cow liver, and egg capsules were collected. Following feeding, water was replaced. Animals were matched for sizes before experiments. Eggs collected were checked for hatchlings 3 weeks after collection.

### Identification and nomenclature of planarian IRX1-like genes

Planarian genes homologous to human IRX1 were identified by blastp (Altschul *et al*, 1990) (e-value ≤ 1×10^-5^) with the full-length human protein sequence against the translated *S. mediterranea* proteins of the genome. Blastp was performed using TBtools-II v2.460 (Chen *et al*, 2023). Top hits were assigned names based on previous literature, domain prediction and phylogenetic analysis. Protein domains and motifs were predicted using InterPro 108.0 (Blum *et al*, 2025).

### Phylogenetic analysis

Protein sequences for irx family genes across species were obtained from UniProtKB (UniProt, 2025). A phylogenetic tree was constructed in MEGA12.1.2 (Stecher *et al*, 2026) by first aligning the sequences using MUSCLE (Edgar, 2004). Then, likelihood phylogeny reconstruction was performed using the Maximum Likelihood method and based on the Jones-Taylor-Thornton (JTT) model with uniform mutation rates and use of all gaps. For the more comprehensive analysis with 74 proteins, the AI program, Claude, was used to build the tree. Retrieved protein sequences were aligned with MAFFT v7.526 (L-INS-i, ––maxiterate 1000), columns with more than 50% gaps were removed, and the tree was inferred with IQ-TREE 3.1.2 under the main-tree model JTT+F+I+G4 with 1,000 ultrafast bootstrap and 1,000 SH-aLRT replicates (seed 20261011). The tree was rooted on Mkx, which is a single tip in this run, ladderized, and drawn in R 4.4.2 with ape 5.8.1, ggtree 3.14.0 and ggplot2 4.0.0.

### Quantitative PCR

Total RNA of whole worms of different ages (6MO, 8MO, 12MO, 15MO, 17MO, n = 3 each age) was extracted as previously described (Dai *et al*., 2025). The RNA was then reverser-transcribed into complementary DNA (cDNA) using MultiScribe Reverse Transcriptase kit (Invitrogen, Cat: 4311235). Primers for *irx-1a* and the reference gene (TBP) were designed using the NCBI Primer-BLAST tool (https://www.ncbi.nlm.nih.gov/tools/primer-blast/). The design parameters were set to ensure optimal performance and specificity: PCR product size: Min=60; Max=120; Primer melting temperature: Min: 60, Opt: 62, Max: 64; Max Tm difference: 2. To confirm amplification of cDNA and exclude genomic DNA contamination, all primer pairs were designed to span an intron-exon junction. All primer pairs’ specificity were validated before formal run by examining the melting curves. qPCR was performed using the Radiant Green Lo-ROX qPCR Kit (Alkali Scientific, Cat: 50-233-5931) and the Applied Biosystems QuantStudio Pro 6 Real-Time PCR system. The expression level of *irx-1a* was calculated using the *ΔΔC_T_* method. First, the *C_T_* values of the reference gene was subtracted from the *C_T_* value of target genes for each sample to determine the *ΔC_T_*. To calculate the *ΔΔC_T_*, the mean *ΔC_T_* value of the 6MO samples (the youngest cohort, serving as the control group) was subtracted from the *ΔC_T_* of all other samples. The final relative expression level was calculated using the formula 2*^-ΔΔCT^*, representing the fold change in *irx-1a* expression relative to the 6MO control group.

### RNA interference

Genes were cloned from cDNA libraries prepared from RNA of sexual *S. mediterranea* using the GeneRacer Kit (Invitrogen). Double-stranded RNA was transcribed in-vitro using T7 RNA polymerase and treated with DNase and purified using the Monarch RNA Cleanup Kit (NEB). RNA-mediated interference food was prepared by adding double-stranded RNA to liver paste (100ng/μl). Control double-stranded RNA was generated using the GFP gene. Animals were fed RNAi food weekly.

### HCR FISH

HCR RNA FISH (Molecular Instruments) was performed on animals starved for one week. Briefly, animals were fixed using the Nitric Acid/Formic Acid (NAFA) protocol (Guerrero-Hernandez *et al*, 2024), permeabilized with Proteinase K, hybridized with probes and hairpins, and cleared with RapiClear prior to imaging.

### Microscopic image collection and quantification

Live animals were imaged using a Leica S9i microscope with the Leica Application Suite (LAS X). Confocal images were taken with a Nikon A1 inverted point scanning confocal microscope. The same settings were used for all images of an experiment. Confocal images were imported into Imaris for background removal and quantification. Fiji was used for final image processing.

### Lysate treatment to rescue fertility

One 6-month-old fertile planarian was flash frozen with liquid nitrogen. Lysate was extracted by thawing the animal, homogenizing with 500ul of CMF buffer (Wagner et al. Science 2011) and spinning to remove insoluble debris. After feeding regular liver, planarian water in the container was replaced with 250ml of fresh Montjuïc water containing 500ul of lysate. 5 containers with 4 animals each for control and lysate-treated conditions. Total 10 containers. The animals used to start the assay were 22-month-old with no hatchlings (reproductively senescent). 40 healthy animals were mixed first and then randomly distributed into the 10 experimental containers. Lysate water was replaced weekly after liver feeding. Eggs were collected weekly.

### Conditioned planarian water treatment to rescue fertility

20 boxes of old planarians from 13MO to 20MO (LAF 2024 Dec, 2025 Jan, Mar, Apr, May, and June), were separated into treatment and control groups with comparable age groups each. After liver feeding, water in the control group was replaced with 1-week-old Montjuïc water collected from containers housing old worms of similar ages. The treatment group used 1-week-old water collected from containers housing young worms (LAF 2026 Jan, Feb, Mar; 4-6MO at experiments). Eggs were collected on the feeding day and tracked for fertility. The amount of water added was consistent and relied on the markings on the box: small box 250mL, big box 1250mL.

## Acknowledgements

We thank Felicia Chen, Selene Alatrach and Christine Shu for their assistance in the project, and Dr. Carlos Giovanni Silva Garcia for insightful feedback on drafts of the paper. We observed the Global Code of Conduct for Research in this publication. This research was supported by the Glenn Foundation for Medical Research, grant number 0423 from the Global Consortium for Reproductive Longevity & Equality, AFAR, The Pew Charitable Trusts and the National Institute on Aging (NIA) of the National Institutes of Health under award numbers DP2AG093207 and R21AG084959 (to L.G.). The content is solely the responsibility of the authors and does not necessarily represent the official views of the National Institutes of Health or other funding agencies. The funders had no role in study design, data collection and analysis, decision to publish or preparation of the paper. Claude was used to improve the clarity during manuscript writing.

## Contributions

**Peter Lin, Xiaoting Dai**: Conceptualization; Data curation; Formal analysis; Validation; Investigation; Visualization; Methodology; Writing—original draft. **Maria Sun, Junhan Wang**: Investigation; Data curation; Formal analysis. **Xinghua Li**: Software; Formal analysis. **Longhua Guo**: Conceptualization; Resources; Supervision; Funding acquisition; Investigation; Visualization; Writing—original draft; Writing—review and editing.

## Ethics declarations

The authors declare no competing interests.

## Data Availability

Image Source Data are deposited in Zenodo: https://doi.org/10.5281/zenodo.24517743.

## Movie EV1 Expression of *SOSd* and vitelline cells are in different spatial domains of the planarians

The video shows a confocal *z*-stack of HCR-FISH of a 6MO planarian tail with *SOSd^+^* and *tyrosinase^+^* yolk cells, from ventral to dorsal. Step depth, 1µm. The video shows the lack of *SOSd*^+^ and *tyrosinase^+^* vitelline cell adjacency.

## Figure Legends

**Figure EV1.**
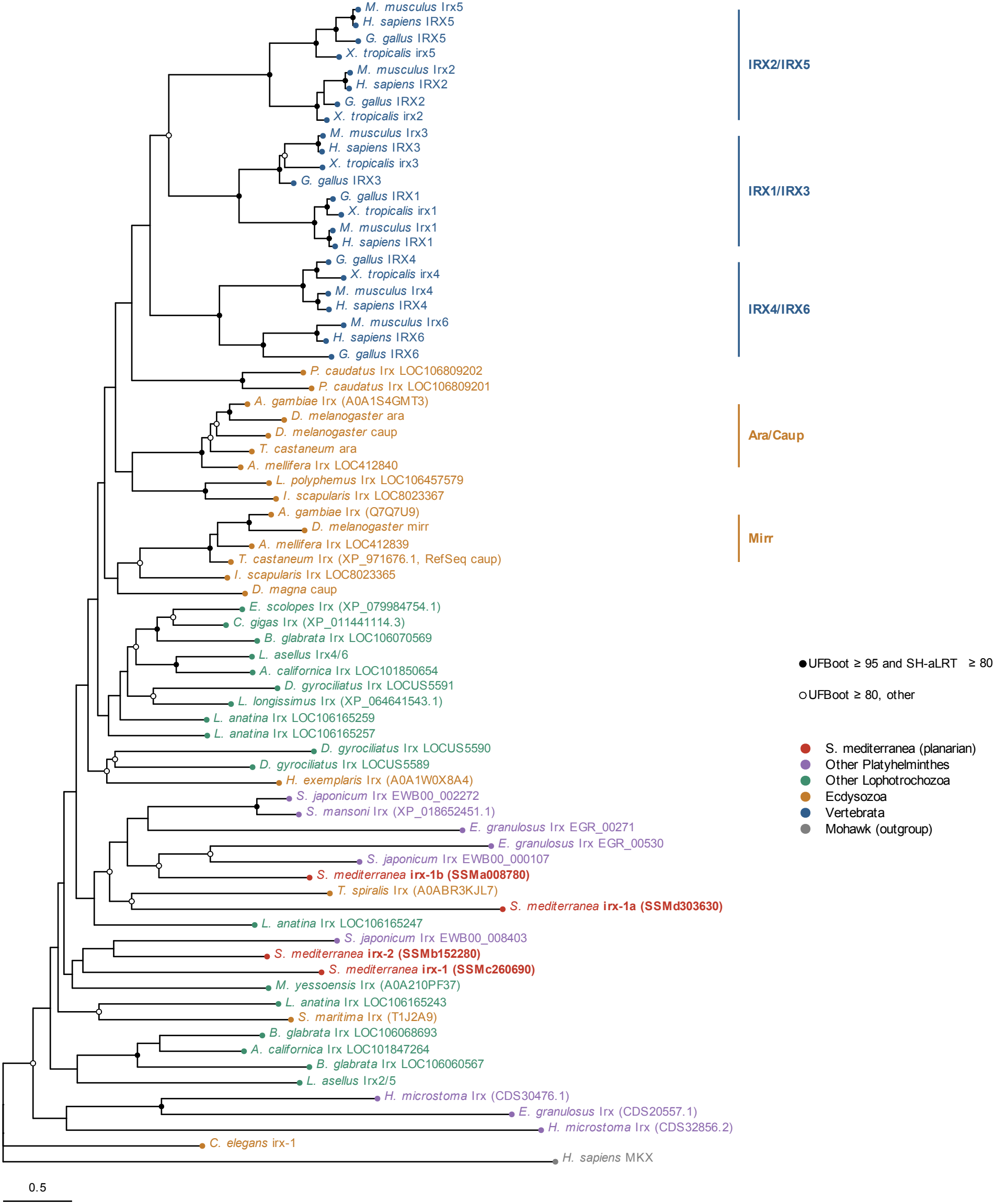
Maximum-likelihood tree of planarian Iroquois family genes 74 proteins in the tree: 4 *Schmidtea mediterranea* Irx (red, bold; irx-1, irx-1a, irx-1b, irx-2), 23 vertebrate IRX (blue), 19 ecdysozoan Irx (orange), 18 Irx from other lophotrochozoans (green) and 9 Irx from parasitic flatworms (purple). The tree is rooted on 1 Mohawk (Mkx) protein (grey). Filled circles: UFBoot ≥ 95 and SH-aLRT ≥ 80 (29 of 71 supported internal nodes). Open circles: UFBoot ≥ 80 for the remaining nodes (16). Unmarked nodes: UFBoot < 80. Brackets mark IRX1/IRX3, IRX2/IRX5, IRX4/IRX6, Ara/Caup, Mirr, whose members remained monophyletic. Labels give species and gene name; proteins without a gene name are labelled by locus or accession. Scale bar: 0.5 substitutions per site.

**Figure EV2.**
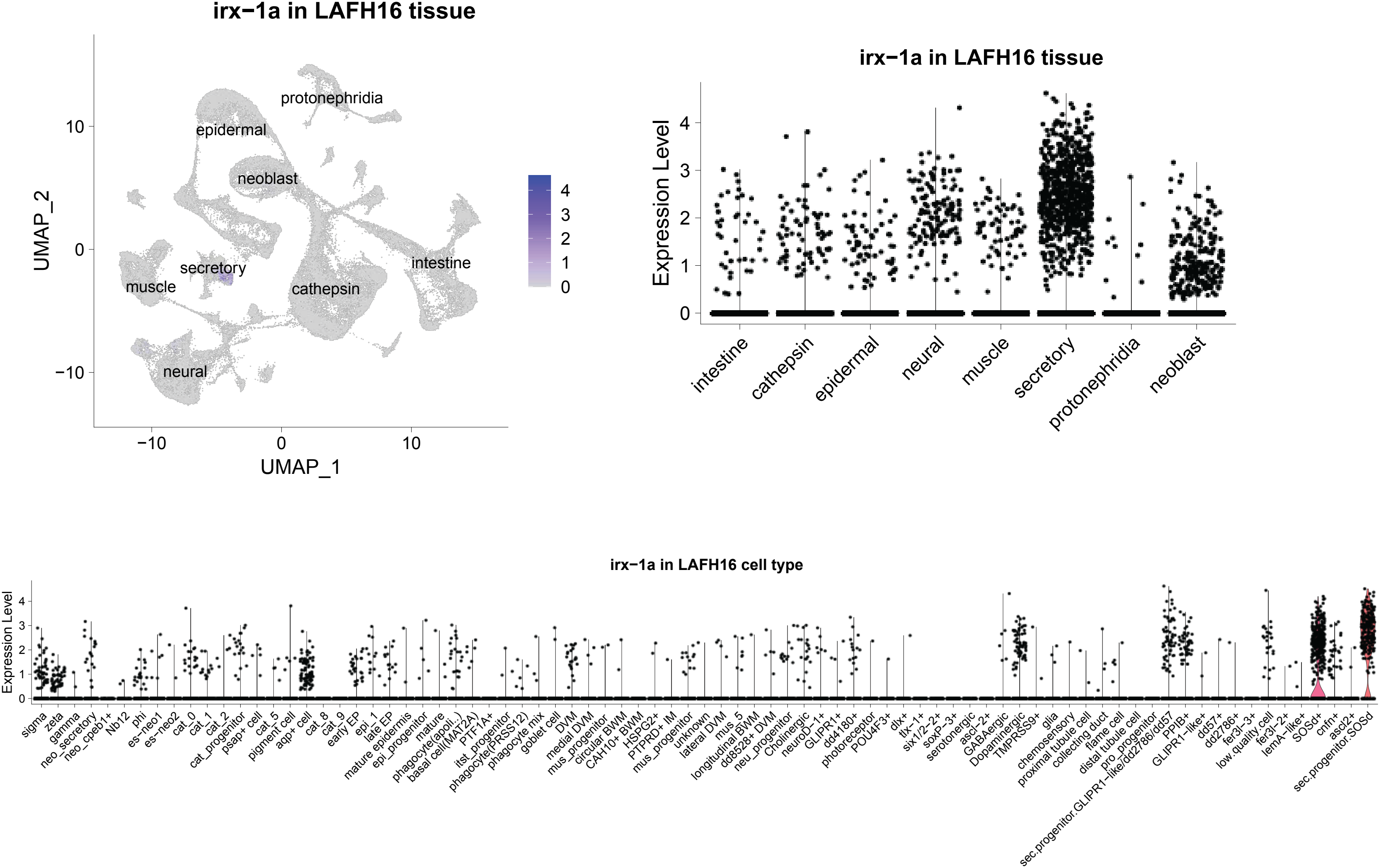
*irx-1a* expression in single cell datasets (top left) feature plot of tissues in the single cell datasets of planarian heads (*Dai et. al. 2026*). Blue dots = *irx-1a* cells. (top right) violin plot of tissues in the same dataset. (bottom) violin plot of cell types in the same dataset.

**Figure EV3.**
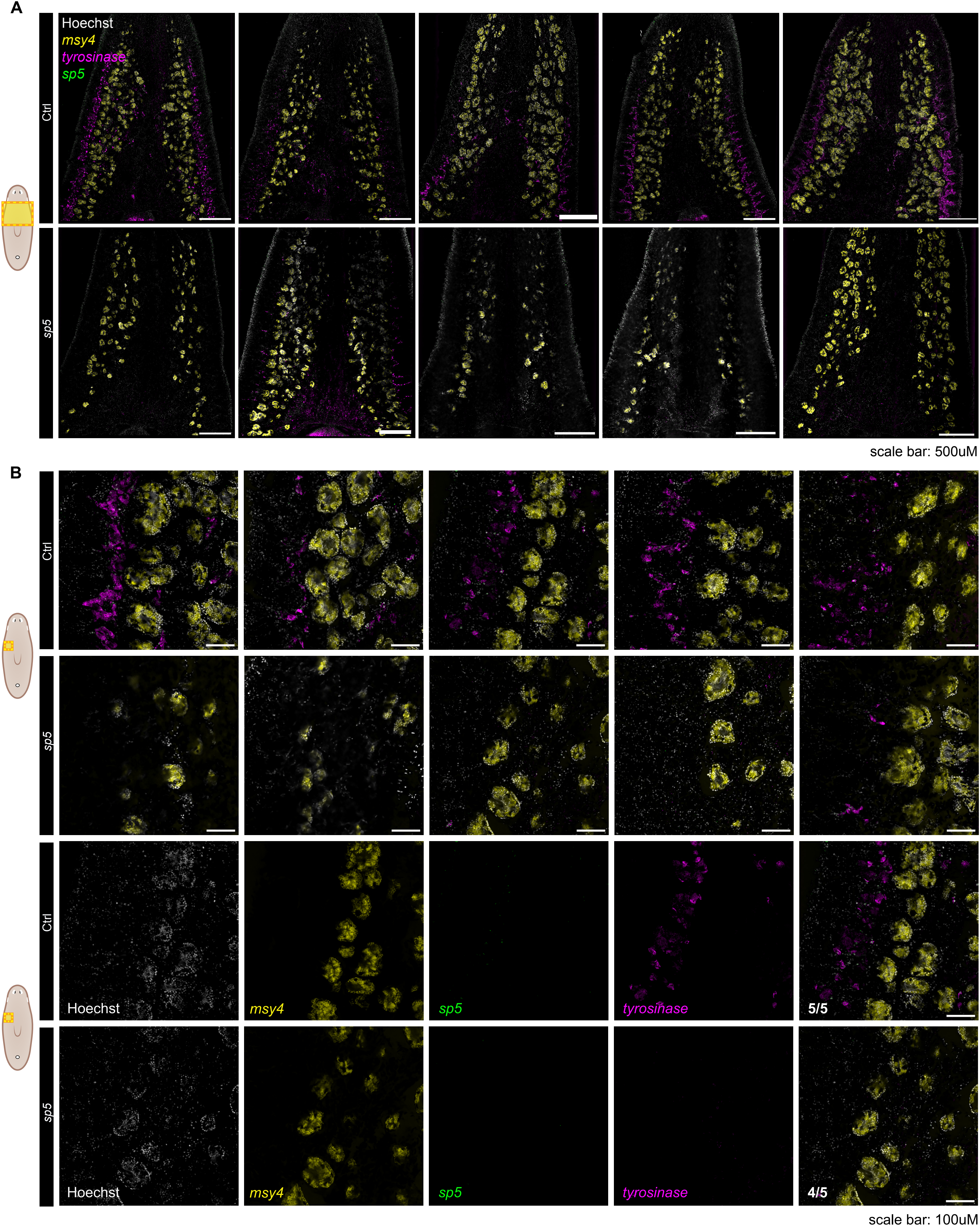
Testis and vitelline cells in *sp5* RNAi animals. A. HCR-FISH images show *msy4*^+^ testis, *tyrosinase*^+^ yolk cells, and *sp5* puncta in the trunk region of control and *sp5* RNAi animals. Scale bar = 500µm. N=5. B. Zoom-in images showing the presence of *msy4*^+^ testis, *tyrosinase*^+^ yolk cells, and *sp5* puncta. Scale bar = 100µm. N=5. C. Representative HCR-FISH images showing depletion of vitelline cells in *sp5* knockdown animals. Scale bar = 100µm.

**Figure EV4.**
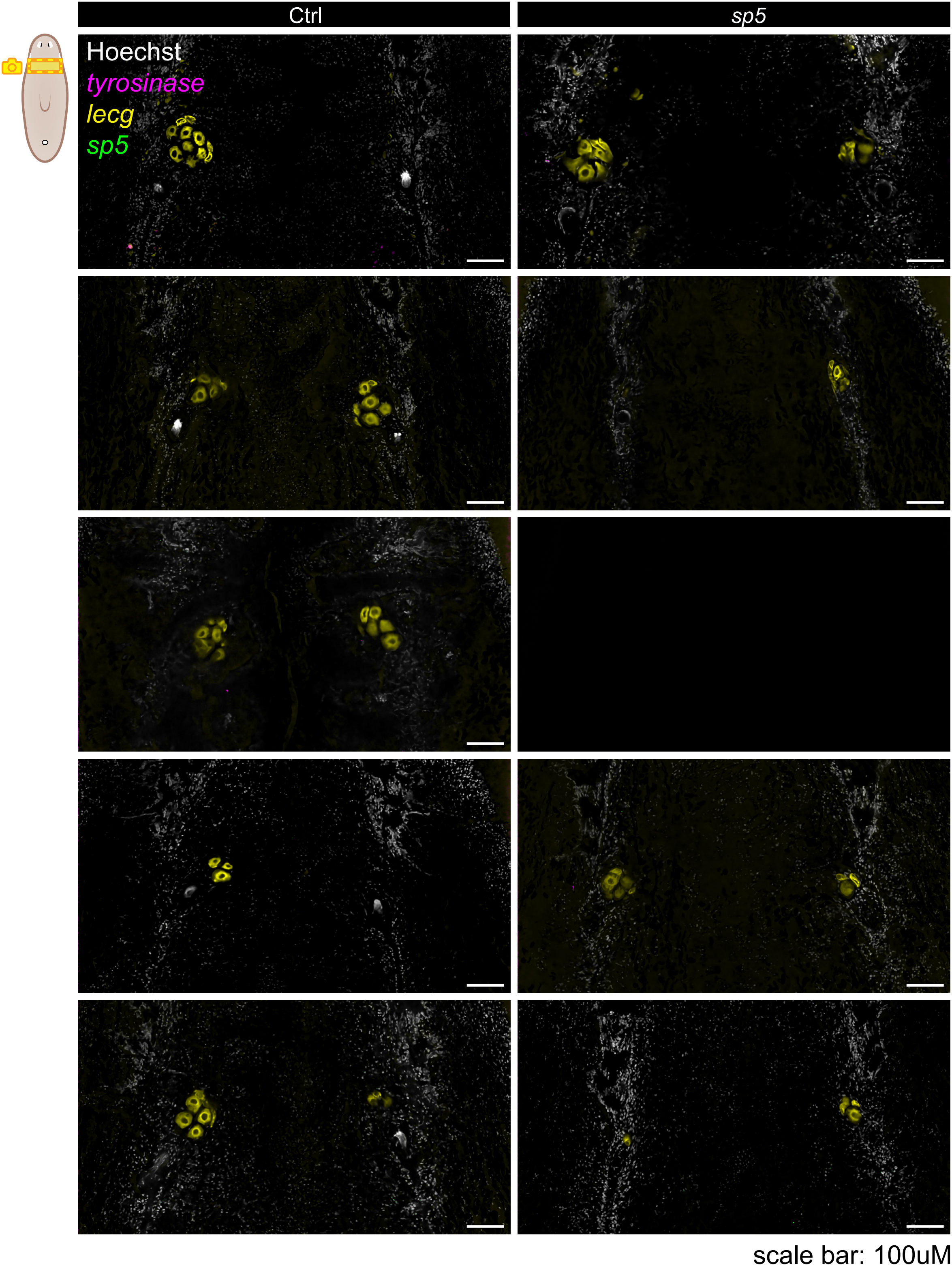
Ovaries in *sp5* RNAi animals HCR-FISH images showing the presence of *tyrosinase^+^* yolk cells, *lecg*^+^ oocytes, and *sp5* puncta in the ventral domain of 10MO-18Wpa animals fed control or *sp5* RNAi food for 7 weeks. Scale bar = 100µm. N=5

**Figure EV5.**
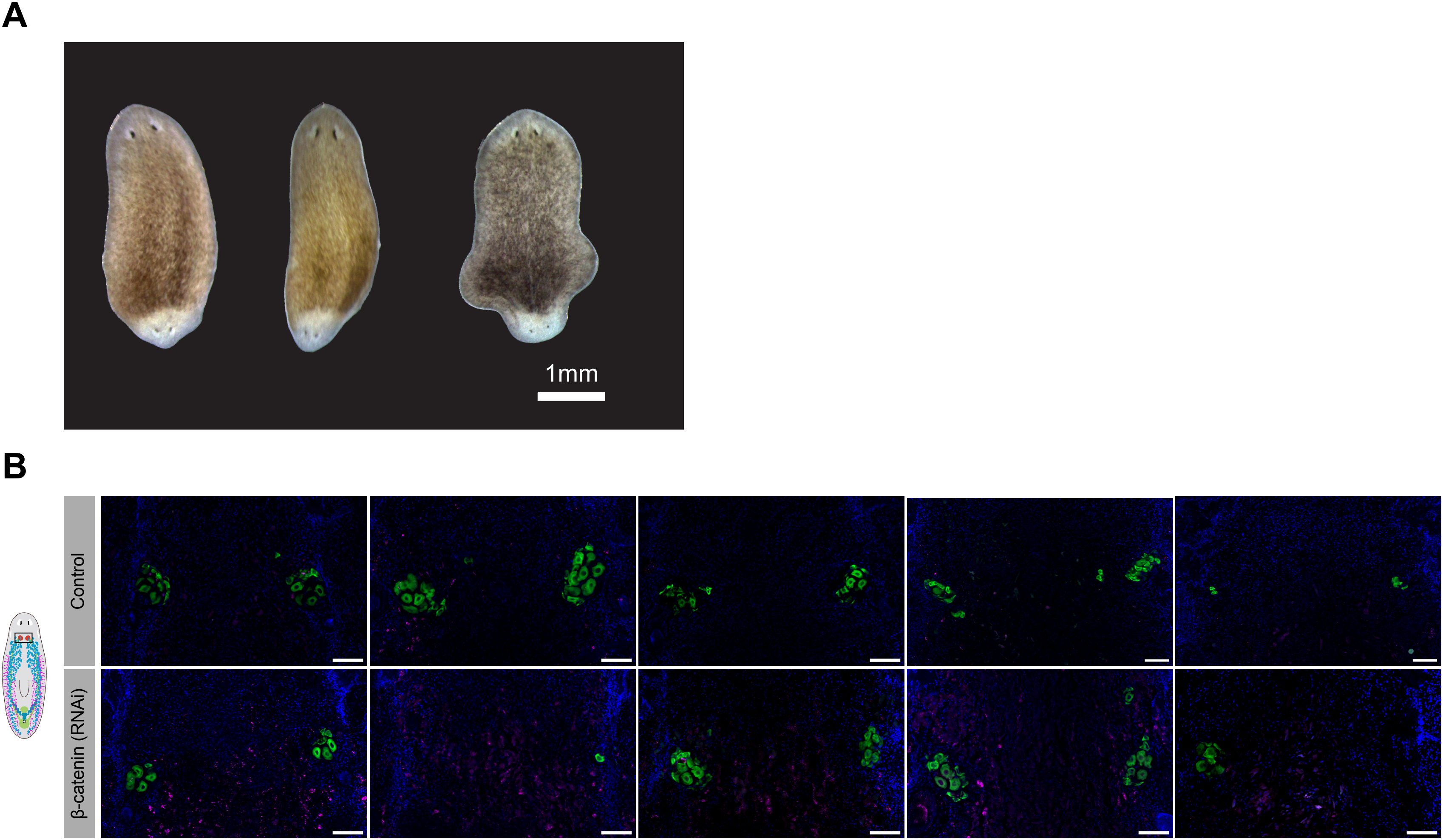
*β-catenin* RNAi Phenotypes A. Anterior fragments regenerated heads at the tail region after β-catenin RNAi. Scale bar = 1mm. B. HCR-FISH images showing *lecg^+^* oocytes in *β-catenin* RNAi and GFP RNAi conditions. Scale bar = 100µm. N=5.

**Appendix Figure S1.**
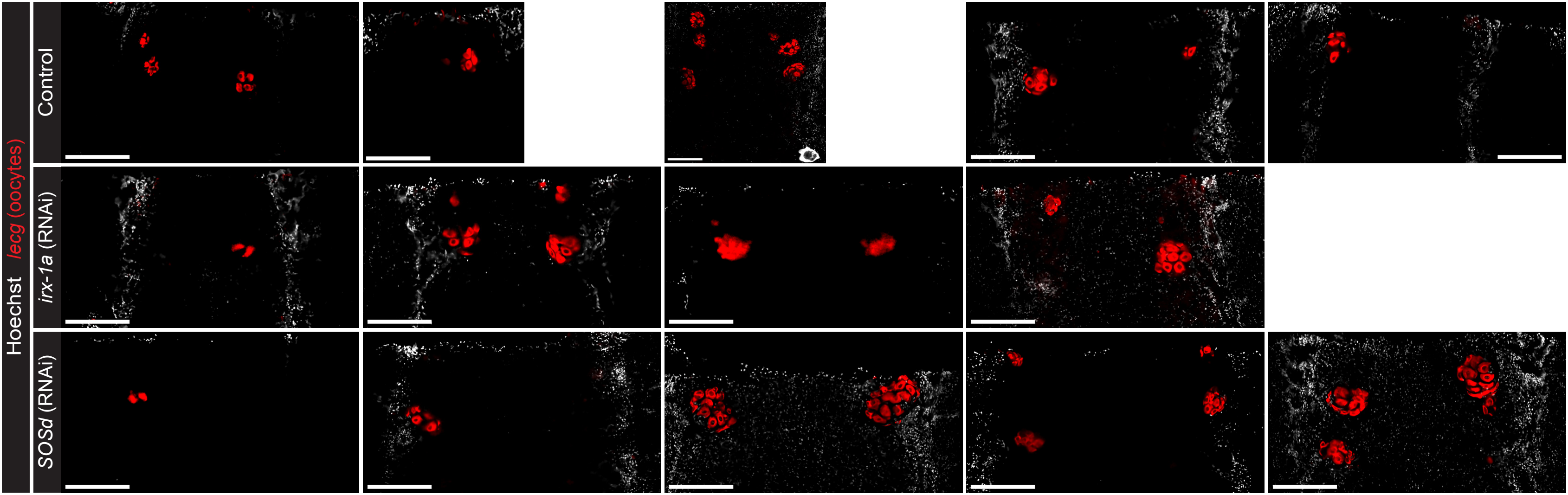
Ovaries in GFP, *irx-1a,* and *SOSd* RNAi animals. HCR-FISH images showing *lecg*^+^ oocytes in GFP, *irx-1a,* and *SOSd* RNAi conditions. Scale bar = 250µm. N=4-5.

**Appendix Figure S2.**
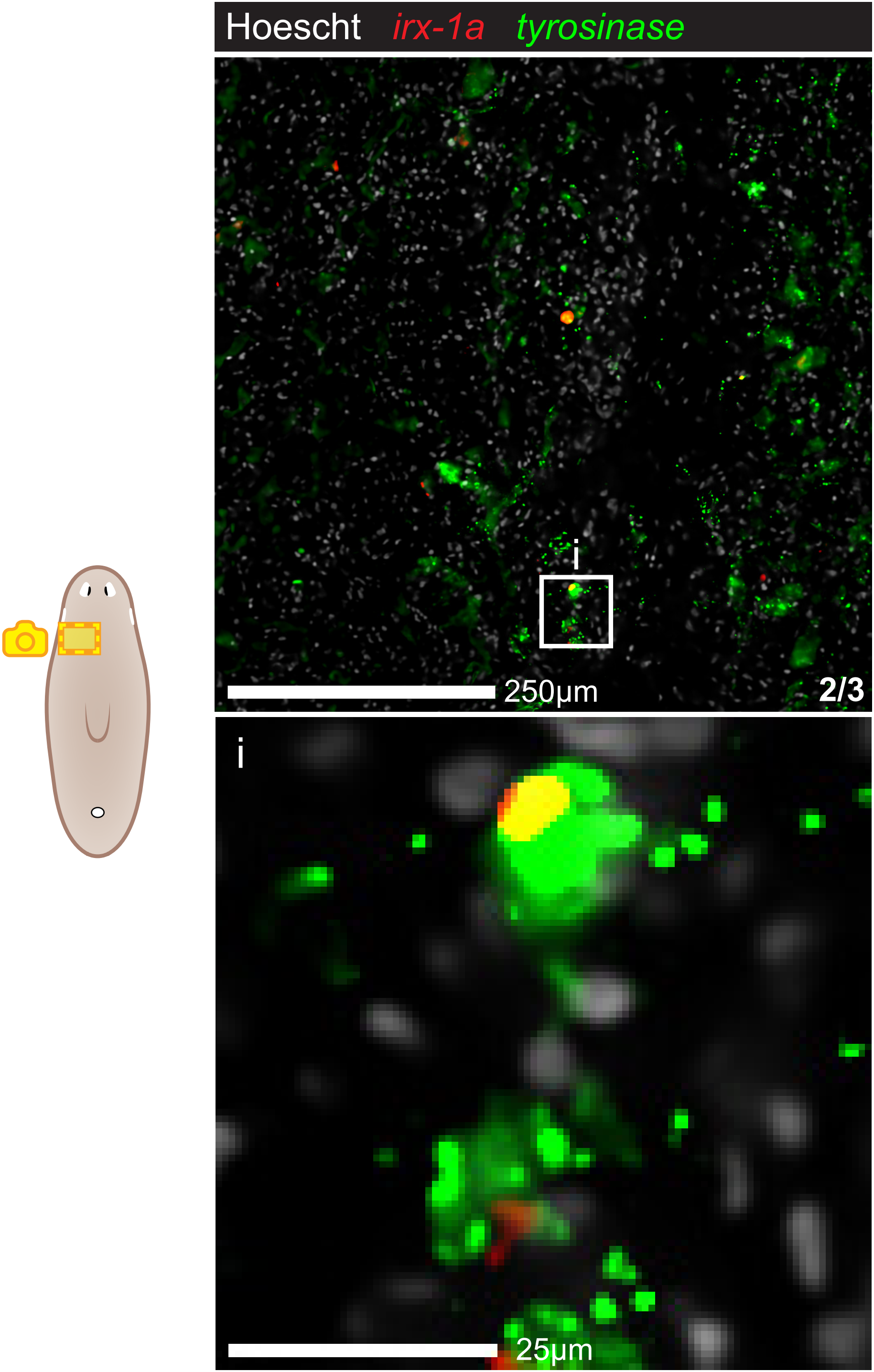
Expression of *irx-1a* in vitelline cells. HCR-FISH images showing the expression of *irx-1a* in *tyrosinase*^+^ yolk cells in the ventral domain of 6MO planarian. Scale bar = 250µm in large view, 25 µm in i. n=3.

**Appendix Figure S3.**
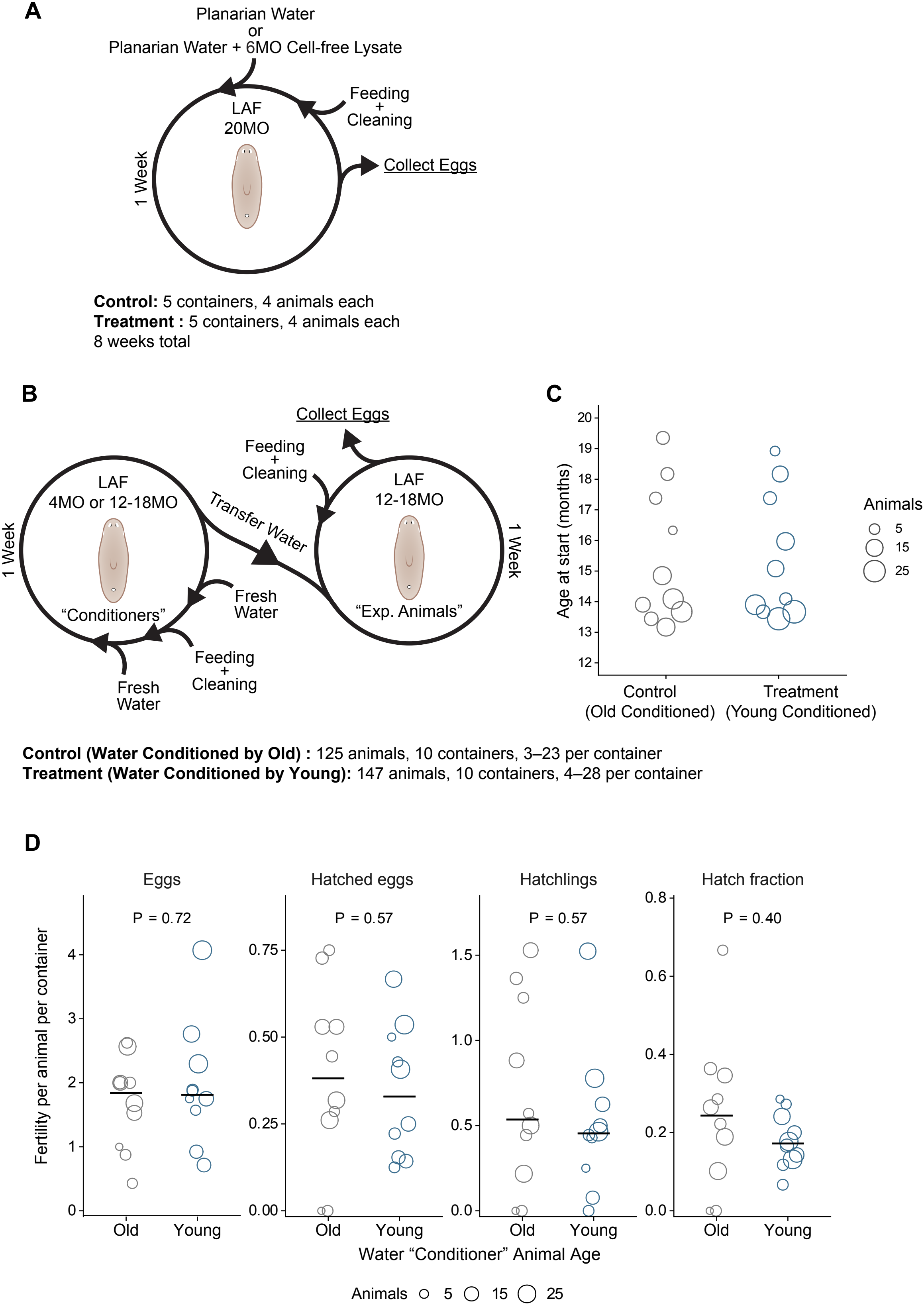
Fertile-planarian-lysate and Fertile-planarian-water treatment. A. 20MO planarians (n=4 each, in 5 replicates) were maintained with weekly change of fresh Montjuïc water. For the treatment group, one fertile planarian was lysed in CMF buffer (Wagner et al. Science 2011). The supernatant was added to the fresh culturing water after feeding and water change. 5 containers each for control and treatment conditions. B. Animals between 13MO and 19MO were treated with infertile/old-planarian conditioned water (Control), or fertile/young-planarian conditioned water (Treatment). 10 containers each for control and treatment conditions, with variable density. C. Distribution of age and density of animals per container in control and treatment groups. D. Total number of eggs, hatched eggs, and hatchlings per container collected over 9 weeks, averaged by the number of animals. Each ring is a container. The size of the ring reflects number of animals in that container. Hatch fraction = Hatched eggs/eggs.

